# SynteniTOL: A Nextflow Pipeline to Study Microsynteny in Prokaryotic Assemblies

**DOI:** 10.64898/2026.12.21.775741

**Authors:** Manuel Lonigro, Damien Devos

**Affiliations:** Institut Pasteur de Lille, Univ. Lille, CNRS, Inserm, CHU Lille, U1019-UMR 9017-Center for Infection and Immunity of Lille, F-59000 Lille, France

## Abstract

**Motivation:** Conserved gene neighborhoods provide evidence about genome evolution and functional associations. However, large-scale microsynteny analyses often require several independent tools to retrieve assemblies, identify homologs, and integrate genomic context with phylogenetic information.

**Results:** We present SynteniTOL, a reproducible Nextflow pipeline for microsynteny analysis centered on a gene of interest (GOI). Starting from homologous protein sequences and user-selected Clusters of Orthologous Groups (COGs) or custom hidden Markov model profiles, the pipeline retrieves NCBI assemblies, reconstructs proteomes, and identifies target proteins. It generates two complementary genomic-neighborhood datasets: one centered on the proteins supplied in the input FASTA file and another centered on a context-ranked representative GOI. These are integrated with phylogenetic profiling, a phylogeny, and taxonomic annotations in iTOL-compatible outputs. An analysis of 5,979 input protein sequences and 51 profiles demonstrates applicability to thousands of assembly-linked records on workstation-class hardware.

**Availability and implementation:** SynteniTOL is implemented in Nextflow with Docker-containerized dependencies. Source code and documentation are available at https://github.com/ManuLONIGRO/SynteniTOL.

## 1 Introduction

The growing availability of prokaryotic genome assemblies enables comparative analyses of gene organization across increasingly broad sampling (Goodwin et al., 2016; Brezner et al., 2025). Shared microsynteny, the conserved collinearity of small blocks of orthologous loci, provides information complementary to sequence-based phylogenies (Steenwyk and King, 2024). Although gene order generally becomes less conserved with increasing evolutionary distance, some functionally coherent clusters persist across distant taxa (Tamames, 2001; Dandekar, 1998). Their organization can inform hypotheses about functional associations, ancestral operons, and metabolic pathway evolution (Price et al., 2006; Ullah et al., 2022).

Existing tools address complementary aspects of this analysis. MultiGeneBlast searches for homologous multigene modules; SyntTax, GeCoViz, and AnnoView support exploration of genomic neighborhoods; and clinker and FlaGs provide comparative gene-cluster visualizations, with FlaGs also supporting integration with a phylogenetic tree (Medema et al., 2013; Oberto, 2013; Botas et al., 2022; Wei et al., 2024; Gilchrist and Chooi, 2021; Saha et al., 2021). These approaches serve different combinations of homology search, database exploration, and visualization. A complementary use case begins with a user-selected set of homologous proteins and a hypothesis about the protein families expected around their encoding genes. Addressing this question across many assemblies requires linking sequence records to genomic annotations, mapping the expected families, and comparing their local organization with their presence elsewhere in each proteome. Integrating these operations with phylogenetic and taxonomic information facilitates consistent interpretation across the sampled organisms.

SynteniTOL was developed to study the genomic context surrounding a gene of interest (GOI). It combines automated assembly retrieval, profile-based homology searches, genomic-context reconstruction, and phylogenetic and taxonomic annotation in a reproducible Nextflow and Docker workflow. Users specify homologs of the protein encoded by a GOI and the target families to be examined using Clusters of Orthologous Groups (COGs) or custom hidden Markov model (HMM) profiles. The resulting files provide two complementary representations of local neighborhoods: one centered directly on each protein from the input FASTA file and another centered on a context-ranked representative GOI. The phylogenetic profiling distinguishes changes in neighborhood organization from the detection of homologs elsewhere in the genome (Fig. 1). All files are iTOL compatible, supporting comparisons across hundreds or thousands of assembly-linked records without requiring users to coordinate the individual stages manually.

**Figure 1:**
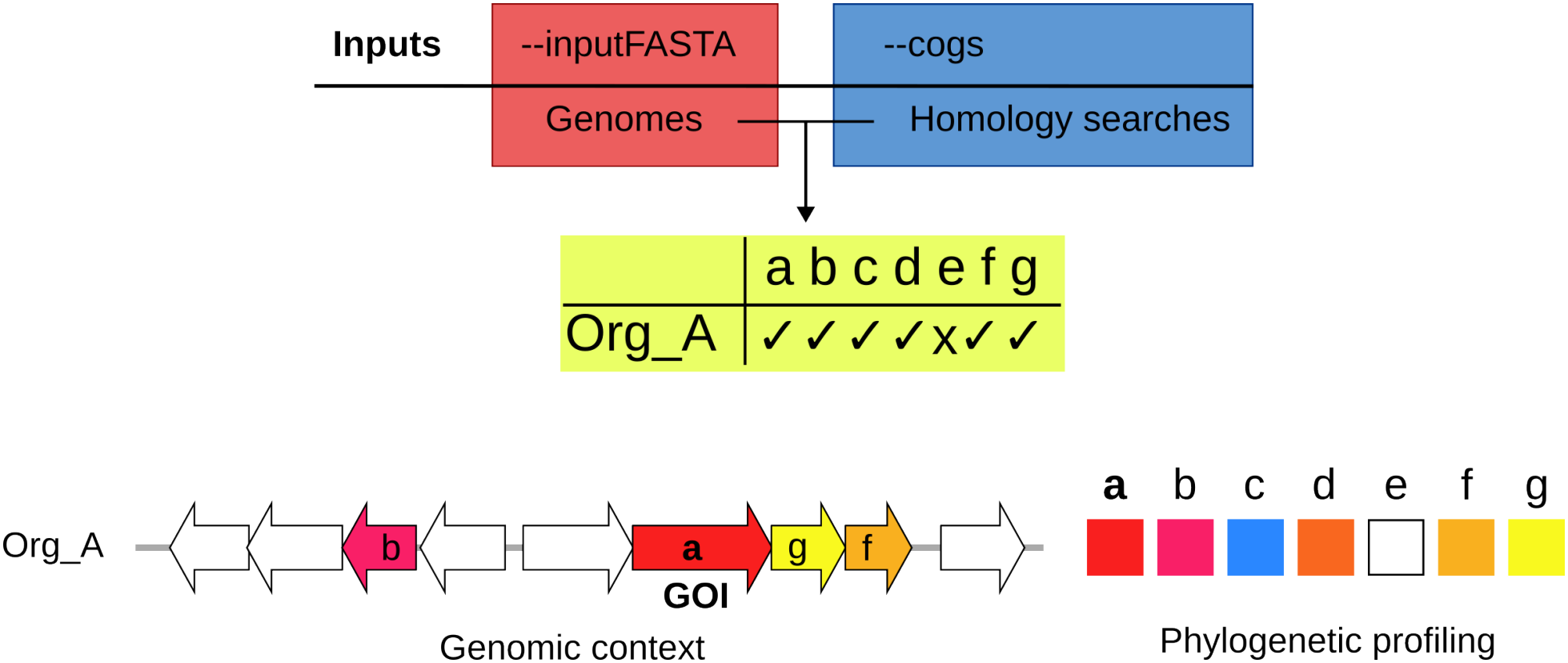
Conceptual strategy of SynteniTOL. The `--inputFASTA` file contains homologs of the protein encoded by the GOI, defining the dataset whose genomic context will be investigated, while `--cogs` specifies target families (a–g). Profile searches generate GOI-centered genomic neighborhoods and phylogenetic profiling. Arrows matching colors identify the same families in both outputs; white represent neighboring coding sequences not assigned to a target profile.

## 2 Materials and methods

### 2.1 Inputs and genome retrieval

SynteniTOL takes as the main input, an amino-acid FASTA file containing homologs of the protein whose genomic context is to be investigated, typically obtained through a user-defined BLASTP search (Camacho et al., 2009). A comma-separated list supplied through the `--cogs` option specifies the COG families to be highlighted in the neighborhood. Unless `--query_profile` is specified, the first COG in this list is used as the anchor profile for the context-ranked synteny analysis. Users may provide independently constructed HMM profiles through `--custom_hmm_profiles` when required, and designate a GOI anchor with `--query_profile`. Figure 2 summarizes the workflow.

**Figure 2:**
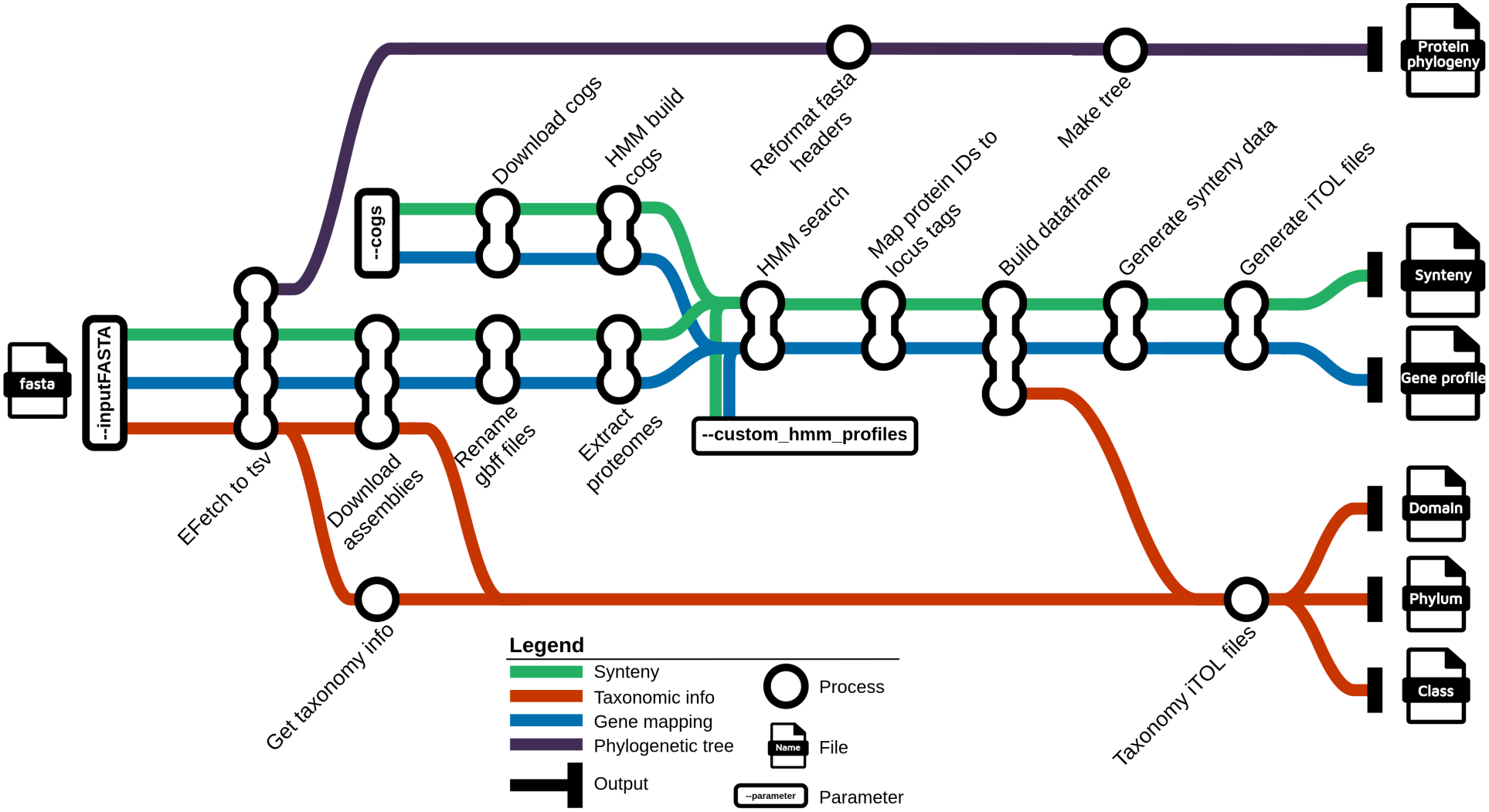
SynteniTOL workflow, from assembly retrieval and profile searches to integrated visualization. Colored paths indicate the principal outputs: genomic neighborhoods (green), phylogenetic profiling (blue), taxonomic annotations (orange), and the protein phylogeny (purple). All outputs are formatted for visualization in iTOL.

Protein identifiers extracted from the FASTA headers are linked to NCBI assemblies through the Identical Protein Groups resource using EFetch (Sayers et al., 2026). The associated GenBank Flat Files (GBFFs) are downloaded, and annotated coding sequences with translation qualifiers are extracted using Biopython to reconstruct a proteome for each retained GBFF record (Cock et al., 2009). Genomic coordinates, gene orientation, locus tags, and organism metadata are retained for downstream analyses. Protein records without an associated assembly accession are reported and excluded from genomic-context analysis.

### 2.2 Profile construction and homology searches

For each requested COG, protein sequences are retrieved from the NCBI COG2020 archive (Galperin et al., 2021), dereplicated with CD-HIT at 90% sequence identity, and limited to the first 500 representative sequences. Remaining sequences are aligned with MAFFT, and HMMER *hmmbuild* is used to generate a profile HMM (Katoh and Standley, 2013; HMMER Development Team, 2023). If provided, custom profiles bypass profile construction. Each profile is searched against every reconstructed proteome using *hmmsearch*; matches must pass the E-value threshold (default 10^*−*5^, adjustable with `--evalue`) and a minimum domain-alignment accuracy (acc) of 0.60. Retained matches are mapped to locus tags and used to construct two complementary iTOL datasets (Letunic and Bork, 2024): profile matches within the selected genomic neighborhood and a binary presence/absence matrix across the complete proteome.

### 2.3 GOI selection and genomic-context reconstruction

SynteniTOL generates two complementary synteny datasets. The first, `itol_synteny_centered_on_fasta_proteins.txt`, reconstructs the genomic neighborhood directly around each protein in the input FASTA file by matching its protein identifier to an annotated CDS in the retrieved GBFF records. The second, `itol_synteny_conserved.txt`, addresses cases in which multiple genes matching the GOI profile are detected in the same organism. To identify the candidate located within the best-conserved neighborhood, the pipeline evaluates the distribution of the requested COG and custom HMM profiles around each candidate. Candidates are ranked according to sequence support, target-profile representation, and centrality, prioritizing loci associated with conserved genomic sectors that may represent operon-like arrangements. Both datasets display genes located within approximately ±50 kb of the selected anchor, and neighborhoods centered on negatively oriented genes are reflected to provide a common orientation.

### 2.4 Phylogeny, taxonomy, and implementation

The workflow was tested with Nextflow v25.10.4 build 11173 and Docker v28.5.1 (Di Tommaso et al., 2017; Merkel, 2014). The protein phylogeny is inferred from the protein sequences in the FASTA file. Headers are relabeled using GBFF metadata, aligned with MAFFT v7.520, trimmed with BMGE v1.12 using BLOSUM30 and an entropy threshold of 0.5, and analyzed with FastTree v2.1.11 using default settings (Katoh and Standley, 2013; Criscuolo and Gribaldo, 2010; Price et al., 2010). Domain-, phylum-, and class-level assignments are retrieved from NCBI Taxonomy and formatted as iTOL annotations (Sayers et al., 2026). The relabeled FASTA file can also be analyzed with another phylogenetic method.

## 3 Performance and example output

As an example, we provide the analysis of the genomic context around fwdA, a key gene of the Wood–Ljungdahl pathway (WLP). The figure shows a subset of a phylogeny comprising 5,979 proteins. The colored genes are involved in the WLP and in the biosynthetic pathways of the different cofactors associated with the branches of this metabolic pathway. The synteny analysis illustrates the conservation of the gene cluster across different phyla. The gene profile further shows the presence or absence of these genes in the genome of each organism. We use `--color_by_group` to display genes involved in the biosynthesis of each cofactor in the same color.

One run per dataset was performed on a laptop running Ubuntu 24.04.4 LTS with an Intel Core i7-9750H processor (six physical cores, 12 logical threads) and 32 GB RAM. Elapsed wall-clock times reported by Nextflow were 22 min, 2 h 46 min, and 2 d 3 h 30 min for inputs containing 39, 314, and 5,979 proteomes, respectively. The unreplicated measurements provide practical runtime estimates rather than a formal scaling benchmark; performance depends on network response, dataset composition, profile searches, and local hardware.

Figure 3 presents a subset of the 5,979-sequence analysis, which searched 51 HMM profiles: 38 derived from COG2020 and 13 supplied as custom profiles. The subset preserves legibility at publication size while illustrating the joint representation of protein relationships, taxonomy, local genomic context, and phylogenetic profiling. All files required to reproduce the complete analysis are provided in the Supplementary Material, while Supplementary Figure 1 shows the complete result.

**Figure 3:**
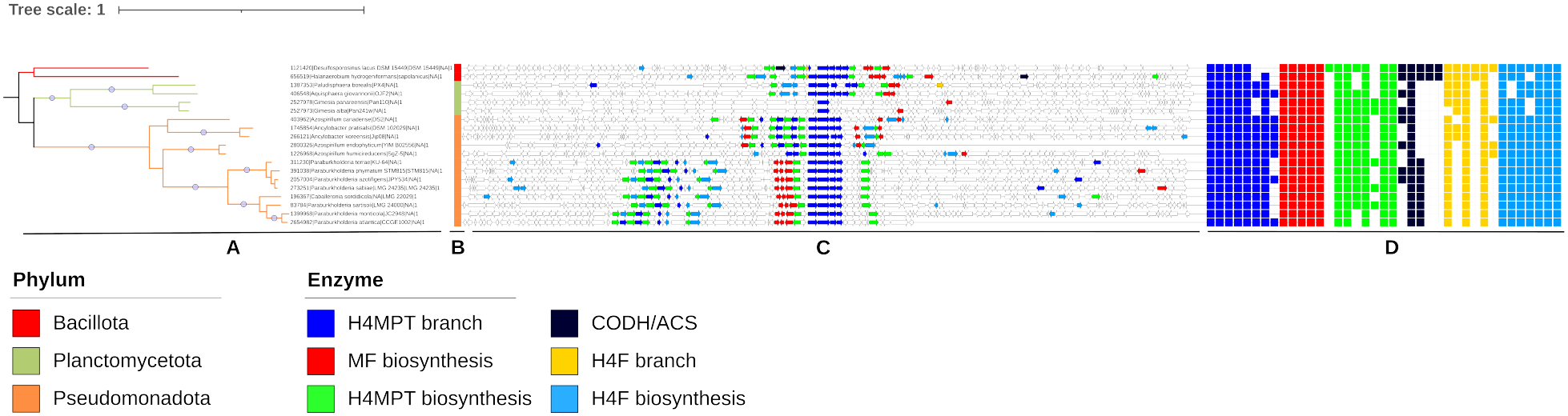
SynteniTOL output for the WLP. Subset of 5,979 sequence analysis. (A) Protein phylogeny labeled with organism names; circles indicate SH-like local support values greater than 0.9. (B) Phylum-level classification, with colors matching the branches in panel A. (C) Genomic neighborhoods within approximately *±*50 kb of the selected gene of interest (GOI), reflected when necessary to give the anchors a common orientation. Colored arrows represent target-profile matches; white arrows represent other coding sequences. (D) Phylogenetic profiling, with colored cells indicating matches passing the search filters. Matching colors in panels C and D identify the same target profiles.

## 4 Discussion

SynteniTOL integrates GOI-centered microsynteny analysis with phylogenetic profiling in a reproducible workflow. Its principal value is the joint inspection of conserved neighborhoods and gene profiling. This distinction can reveal partial neighborhood conservation and patterns consistent with relocation or loss, providing hypotheses about operon organization, metabolic pathway evolution, and functional associations. The two synteny outputs allow users to inspect the exact loci represented in the input FASTA file and, independently, to select a context-supported representative when multiple homologous candidates occur in the same organism. The integrated outputs facilitate exploration of these patterns alongside protein relationships and taxonomy rather than treating neighborhood organization in isolation.

The analysis of nearly 6,000 input protein sequences demonstrates feasibility on workstation-class hardware. Nextflow and Docker simplify coordination of the analysis stages, and iTOL provides an interactive environment for inspecting the outputs. These features support exploratory comparisons across large user-selected datasets; they do not test specific evolutionary mechanisms. Patterns suggestive of horizontal transfer, gene loss, or rearrangement should be investigation through dedicated comparative tools.

Interpretation remains sensitive to assembly completeness, annotation quality, and profile sensitivity. Contig boundaries in incomplete genomes can truncate neighborhoods, and a missing profile match need not indicate biological absence. Locus-tag-based ranking also requires suitable annotation conventions. HMM matches do not alone establish orthology, and genomic proximity does not demonstrate co-transcription. An independently inferred tree with matching leaf labels can replace the provided one for downstream visualization. With appropriate input curation and evaluation of these limitations, SynteniTOL provides a practical framework for investigating gene-neighborhood organization and generating evolutionary hypotheses across prokaryotic assemblies.

## 5 Acknowledgements

We thank Tom De Smet (UNamur, BE), Elkana Koblavi (ULille, FR), and Ndela Seye (ULille, FR) for testing the software and for their valuable feedback and scientific discussions, which contributed to the implementation of new features and improvements in the tool.

We thank past and current members of the microPlatypus lab. The author is funded by the Institut Pasteur de Lille, FR, Le Conseil régional des Hauts de France (dispositif STaRS convention 22008657), L’Université de Lille, Plan d’investissement France 2030 (convention R-ERCGEN-23-007-DEVOS).

