## Supplementary figures and images for "SynteniTOL: A Nextflow Pipeline to Study Microsynteny in Prokaryotic Assemblies"

### Supplementary Figure 1

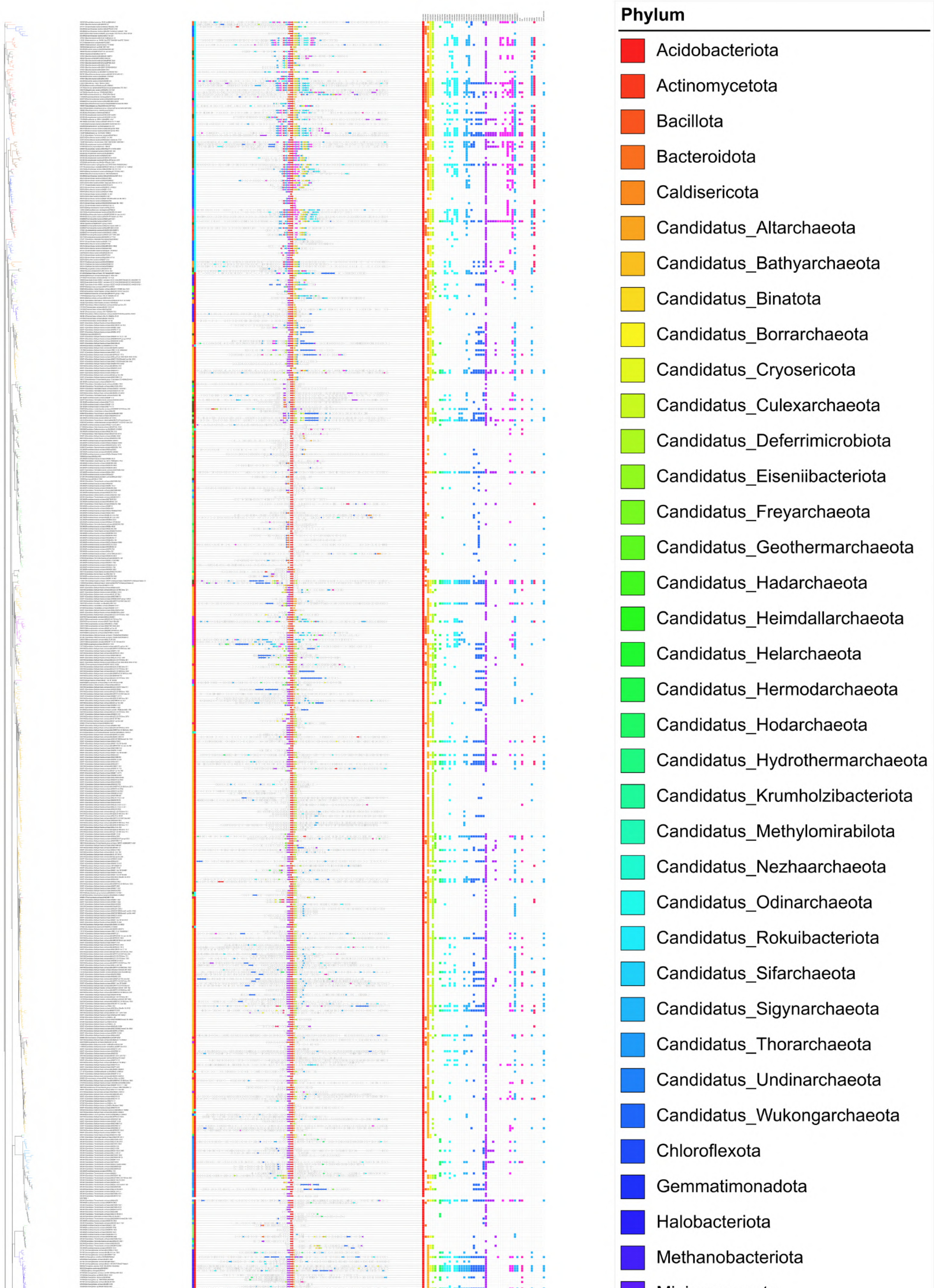

Phylum
Acidobacteriota
Actinomycetota
Bacillota
Bacteroidota
Caldisericota
Candidatus_Altarchaeota
Candidatus_Bathyarchaeota
Candidatus_Binatota
Candidatus_Borrarchaeota
Candidatus_Cryosericota
Candidatus_Culexarchaeota
Candidatus_Deferrimicrobiota
Candidatus_Eiseniibacteriota
Candidatus_Freyarchaeota
Candidatus_Geothermarchaeota
Candidatus_Hadarchaeota
Candidatus_Heimdallarchaeota
Candidatus_Helarchaeota
Candidatus_Hermodarchaeota
Candidatus_Hodarchaeota
Candidatus_Hydrothermarchaeota
Candidatus_Krumholzibacteriota
Candidatus_Methylomirabilota
Candidatus_Nezhaarchaeota
Candidatus_Odinarchaeota
Candidatus_Rokuibacteriota
Candidatus_Sifarchaeota
Candidatus_Sigynarchaeota
Candidatus_Thorarchaeota
Candidatus_Undinarchaeota
Candidatus_Wukongarchaeota
Chloroflexota
Gemmatimonadota
Halobacteriota
Methanobacteriota

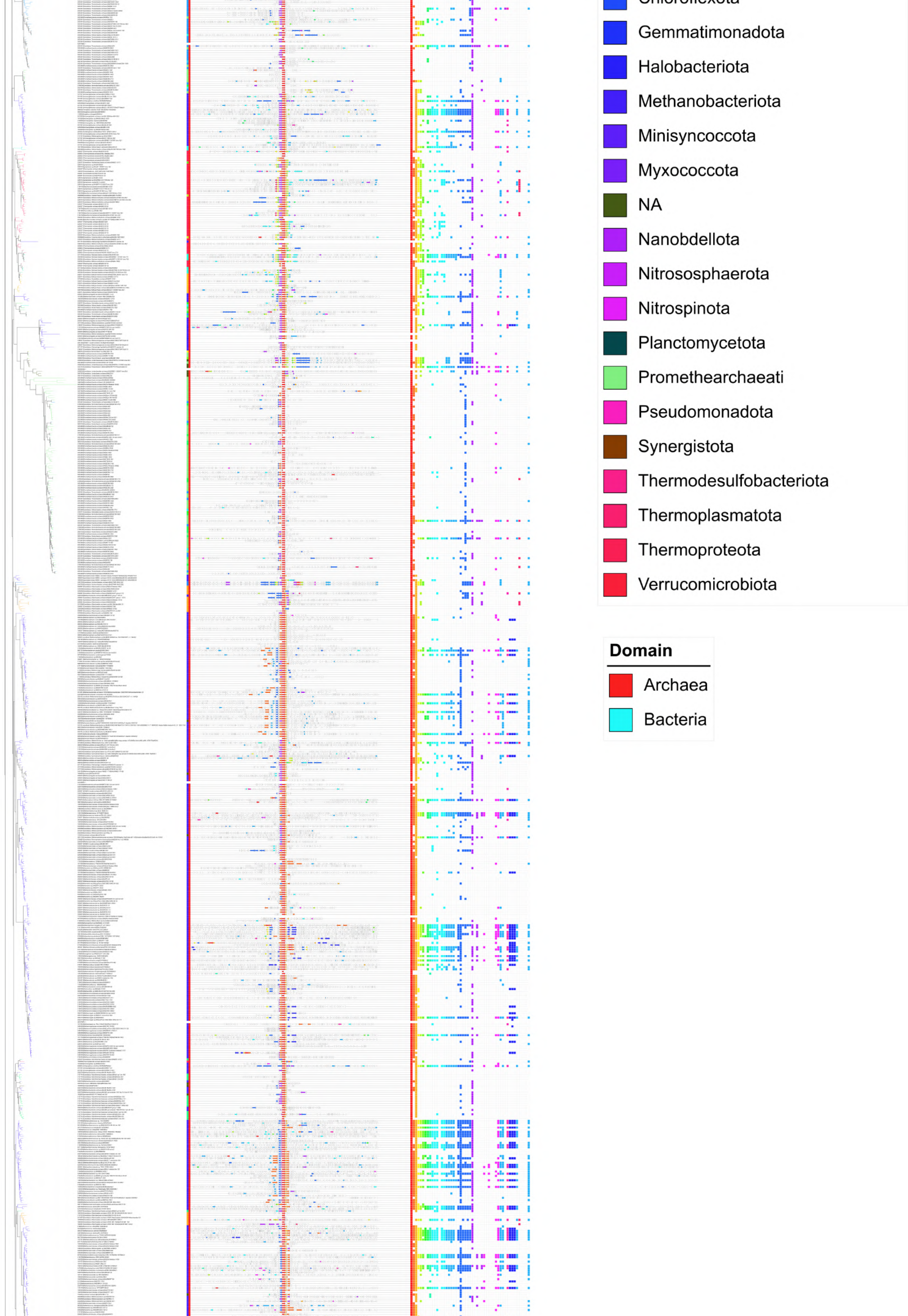

Chloroflexota
Gemmatimonadota
Halobacteriota
Methanobacteriota
Minisyncoccota
Myxococcota
NA
Nanobdellota
Nitrososphaerota
Nitrospinota
Planctomycetota
Promethearchaeati
Pseudomonadota
Synergistota
Thermodesulfobacteriota
Thermoplasmatota
Thermoproteota
Verrucomicrobiota
Domain
Archaea
Bacteria

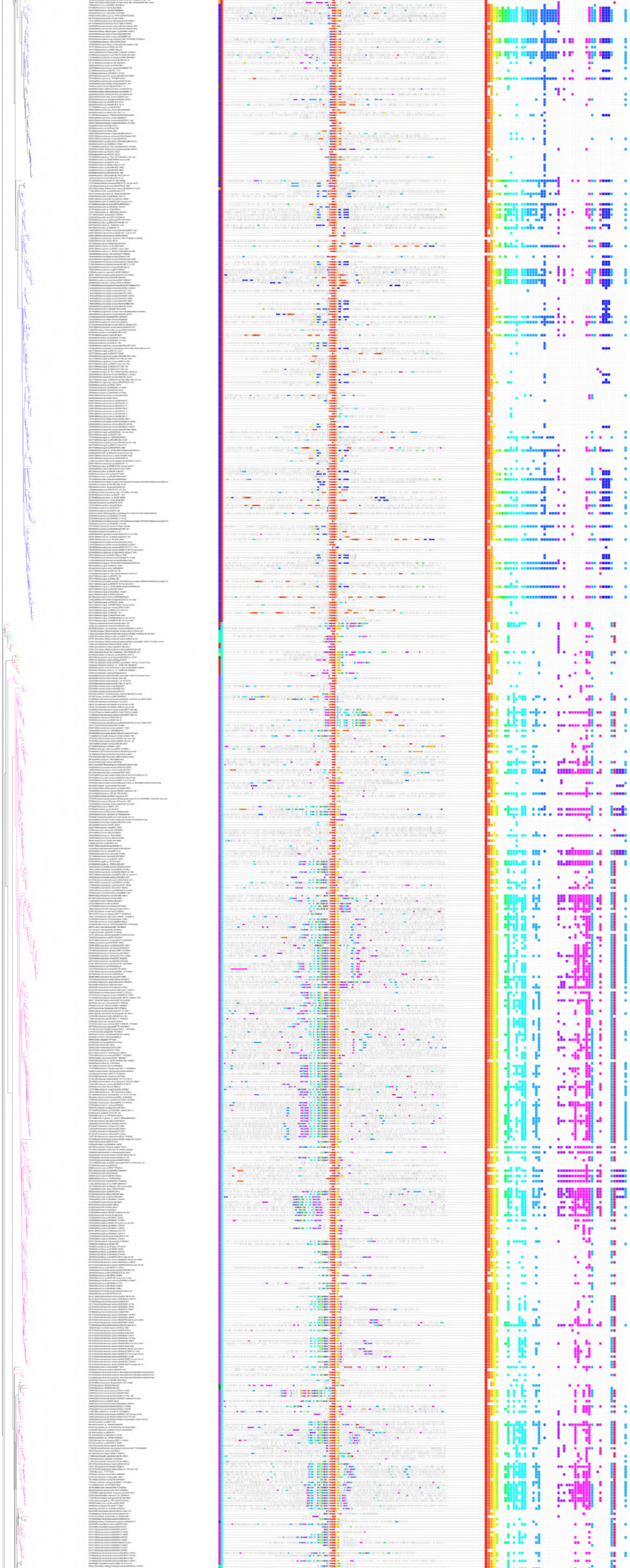

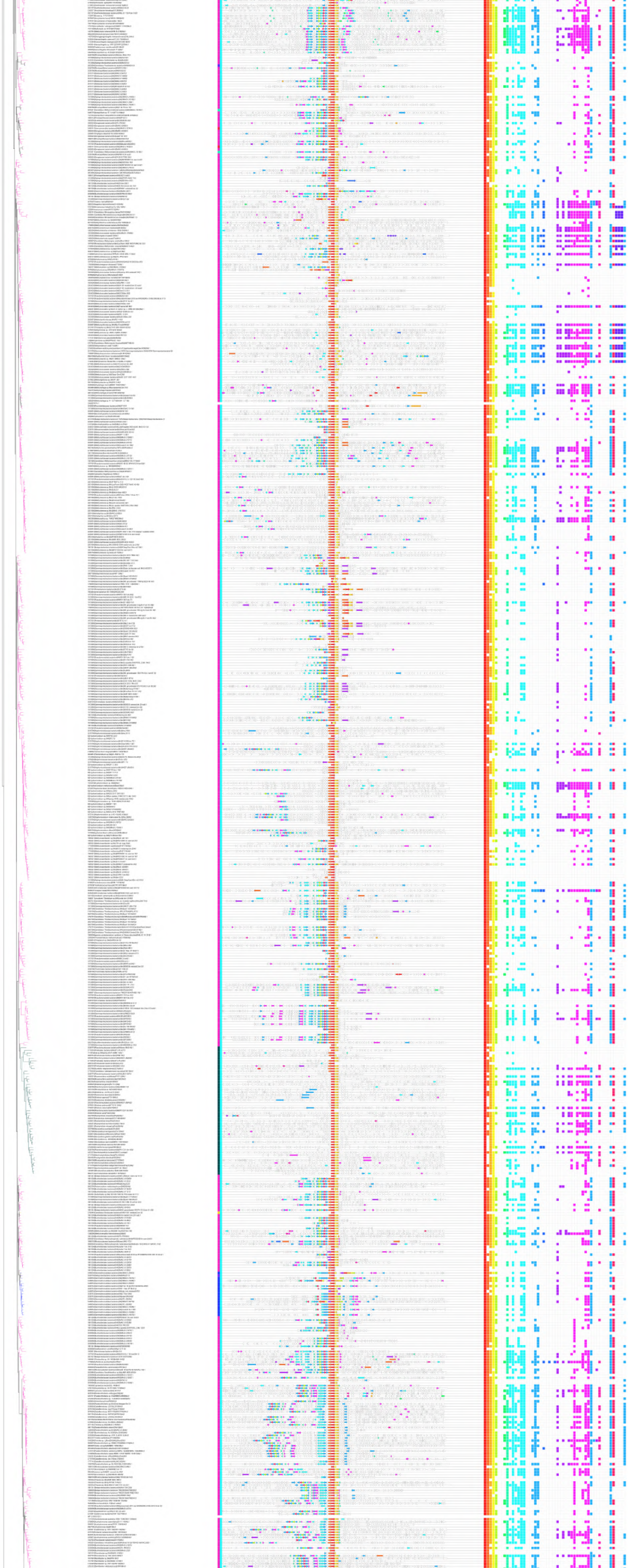

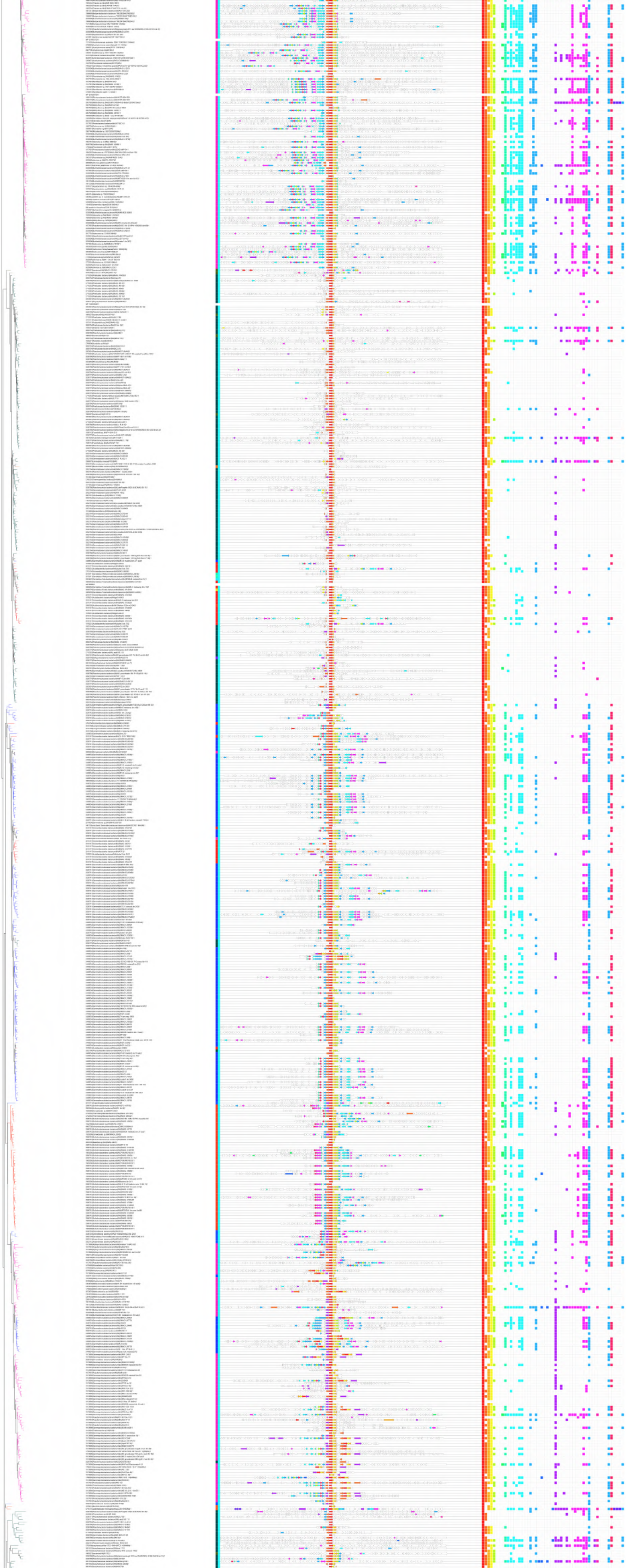

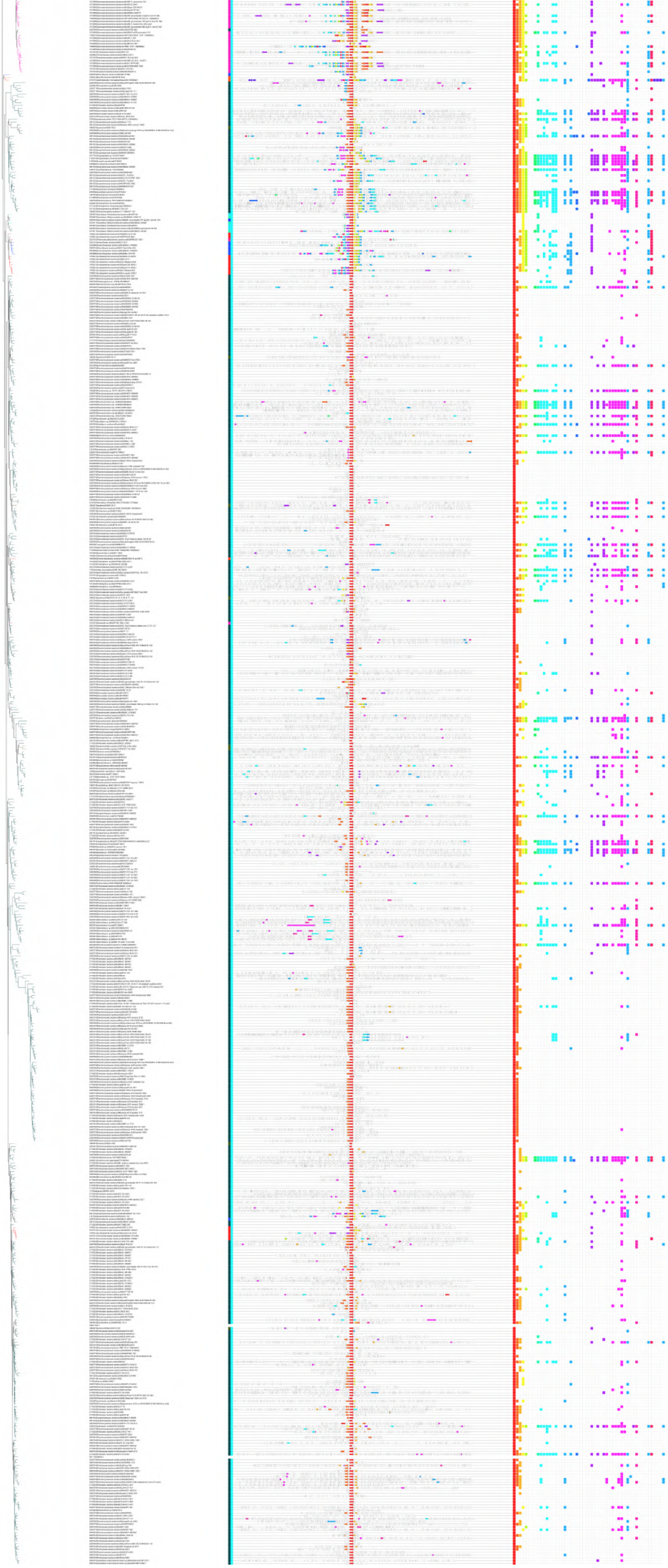
